# Parental genome assemblies and a genome language model prioritize causal genes across structural variants in Oregon Wolfe Barley

**DOI:** 10.64898/2026.12.28.777099

**Authors:** Kazuhiro Sato, Sung-Joon Park, Matthew Brooke, Kenta Shirasawa, Tomokazu Ushijima, Thomas Lux, Manuel Spannagl, Marina P. Marone, Martin Mascher, Robert I. Wolfe, Margaret Krause, Patrick M. Hayes

## Abstract

A single reference genome misses much of the structural and gene-content variation within a crop. The Oregon Wolfe Barley (OWB) doubled haploid (DH) populations, derived from the synthetic parental marker stocks DOM and REC, have been important resources for barley genetics. Here we present chromosome-scale assemblies and transcript-supported gene models for both parents. The parents differ by 29.5 million SNPs, 98,881 transposable-element (TE) indels, 43 inversions, and 1,819 high-confidence genes present at syntenic positions in only one parent. Reflecting their multi-parental breeding histories, the genomes contain divergent and closely related haplotypes, and 98% of the TE indels lie in the divergent regions. Most parent-specific long terminal repeat (LTR) retrotransposon insertions predate domestication. Genetic maps of 175 DH lines link parental variants, mostly structural changes, to 12 classical loci, whereas low recombination and large inversions limit mapping resolution for other traits. We developed LEAD (LOD, Evidence, and Ancestral/Derived) to prioritize candidates within mapped intervals by integrating genetic mapping and parental sequence differences. Using ancestral/derived allele predictions from Evo2 (AUC = 0.88-0.89), LEAD improves the median causal-gene rank at 12 known loci from 30 to 6 and increases the expected recovery across 64 trait intervals from 24% to 50%. The Kazusa OWB genome portal connects phenotypes with candidate variants, supporting barley gene discovery and education.

## Introduction

A reference genome from a single cultivar represents only part of the barley gene pool. The barley pangenome V2 added 52 cultivated and 24 wild accessions to the MorexV3 reference genome (Mascher et al. 2021; Jayakodi et al. 2024), while transcript-supported gene models are available for 20 accessions included in the first pangenome (Jayakodi et al. 2020; Guo et al. 2025a). Many genes and large structural variants are absent from Morex. Consequently, variation in other germplasm may be missed when markers are analyzed against a single reference genome (Jayakodi et al. 2021). Genome assemblies across the genus *Hordeum* have also revealed extensive structural variation between species (Feng et al. 2026; Sato et al. 2026b). Comparisons among accessions or species alone, however, cannot establish how this variation contributes to trait differences within a population. Addressing this limitation requires segregating populations with sequenced parental genomes, yet few barley populations combine parental genome assemblies with numerous segregating classical loci.

The Oregon Wolfe Barleys (OWBs; Reg. no. MP-4, NSL554937MAP) are a highly polymorphic resource for genetics research and teaching. Developed at Oregon State University, the parental lines originated from breeding efforts by the late Dr. R. I. Wolfe, who combined alleles from many mutant stocks with those from locally adapted cultivars. The OWBs derive from a cross between OWB-Dominant (DOM) and OWB-Recessive (REC), which carry dominant and recessive alleles, respectively, at many morphological and developmental marker loci on all seven chromosomes (Wolfe 1972; Wolfe and Franckowiak 1991; Krause et al. 2025). Two doubled haploid (DH) populations were developed from gametes of the DOM × REC F1 by chromosome elimination after crossing with *Hordeum bulbosum* (HB; Costa et al. 2001) and by anther culture (AC; Cistué et al. 2011).

OWB linkage maps have been progressively refined, reaching 1,328 single-nucleotide polymorphisms (SNPs) (Close et al. 2009; Cistué et al. 2011). These maps have supported the mapping of classical loci, transposable element (TE) insertions, and quantitative trait loci (QTLs), as well as the anchoring of the barley physical map (International Barley Genome Sequencing Consortium [IBSC] 2012). However, in the absence of genome sequences for DOM and REC, these loci could only be interpreted in the context of the Morex reference genome. This was a particular limitation for classical traits associated with genes missing from Morex or located in genomic regions with inversions and low recombination. Genome sequences of both parents are therefore needed to characterize the allelic and structural variation underlying these loci.

In this study, we present the first chromosome-scale genome assemblies and transcript-supported gene models for both OWB parents. By comparing the two assemblies with each other and with MorexV3, we identified 43 inversions and 1,819 high-confidence (HC) genes present at syntenic positions in only one parent. We also anchored the genetic maps of both DH populations, comprising 175 lines, to the assemblies. With the maps and transcript data, we characterized cloned classical loci by linking them to their underlying genomic features and examined physical intervals containing uncloned loci and QTLs.

To narrow down candidate genes in intervals where many genes differ between the parents, we developed the LEAD (LOD, Evidence, and Ancestral/Derived) model. It combines the logarithm of odds (LOD) score from genetic mapping with parental sequence differences and ancestral/derived allele predictions using the Evo2 genome language model (Brixi et al. 2026). Together, these resources link classical Mendelian genetics, quantitative trait mapping, and parental genome variation in a single population. All data and tools are available through the Kazusa OWB genome portal for barley research and genetics teaching (https://fgi.kazusa.or.jp/database/OWB/).

## Results

### Chromosome-scale genome assemblies of DOM and REC

We obtained 185 and 206 Gb of HiFi reads for DOM and REC (about 44× and 49× coverage; Table 1) and built chromosome-scale assemblies browsable through an online portal (Fig. 1A). The seven pseudomolecules span 4.22 and 4.19 Gb of the 4.25 and 4.22 Gb assemblies and consist of 573 and 574 contigs (N50 values of 12.9 and 12.7 Mb). An additional 32.5 and 31.9 Mb lie in 272 and 283 unanchored sequences (Supplemental Table S1). The contact maps show the Rabl pattern typical of barley and strong contacts along the diagonal of every chromosome, which support the order and orientation of the contigs (Supplemental Fig. S1A, S1B). Both assemblies are collinear with MorexV3 along all seven chromosomes, apart from the inversions (Fig. 1B). Complete Benchmarking Universal Single-Copy Orthologs (BUSCOs) accounted for 98.1% and 98.2% of the 2,026 embryophyta genes in DOM and REC, comparable to 98.0% in MorexV3. TEs occupied 84.5% of both assemblies (3.59 and 3.57 Gb), similar to the proportion in MorexV3 annotated in the same way (84.6%).

**Fig. 1.**
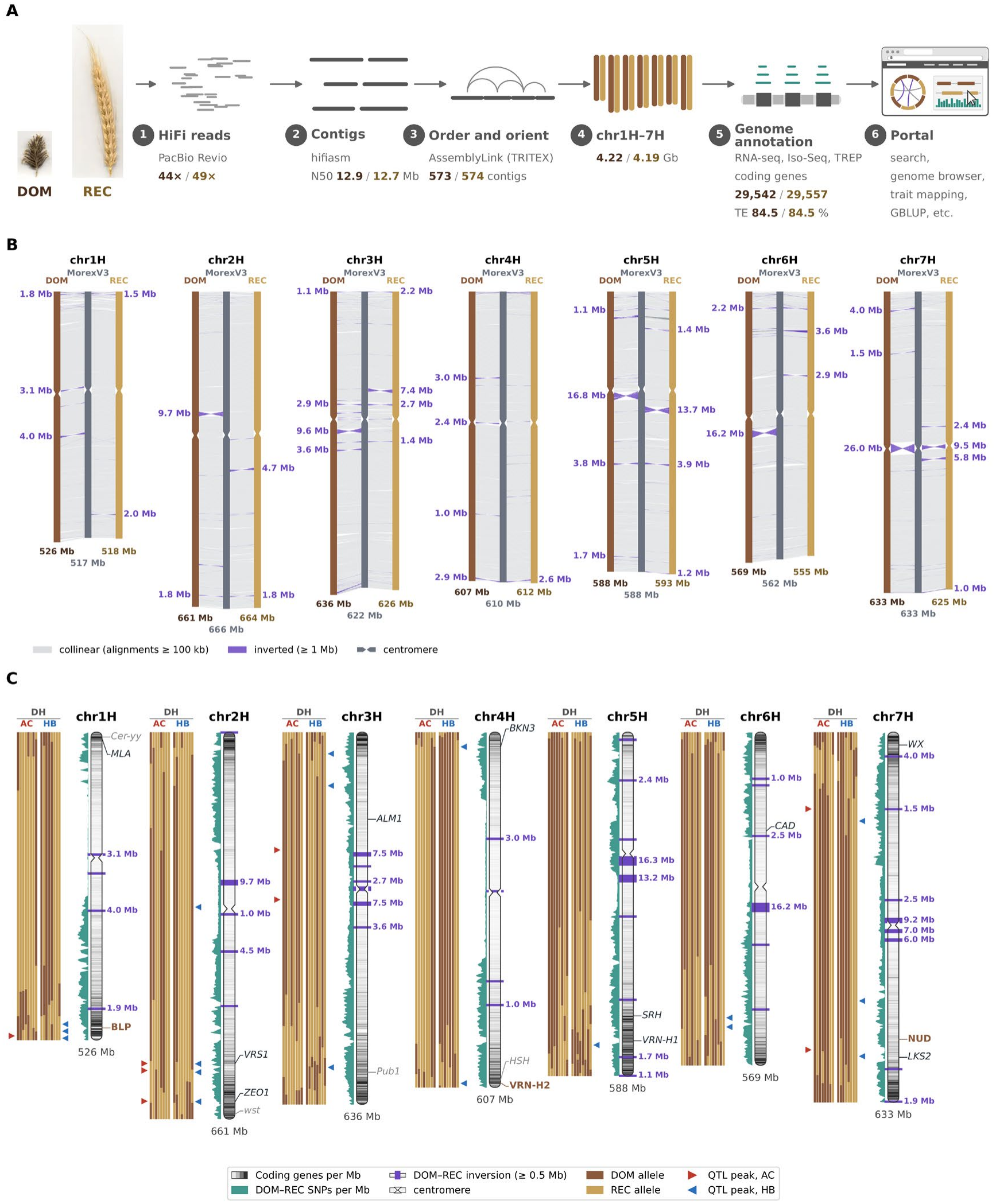
Chromosome-scale genome assemblies of the Oregon Wolfe Barley parents OWB-Dominant (DOM) and OWB-Recessive (REC). (A) Workflow from sequencing to genome portal construction; values, DOM / REC; TE, transposable element; GBLUP, genomic best linear unbiased prediction. (B) Alignment of DOM (left) and REC (right) chromosomes with the MorexV3 reference genome (middle). (C) DOM chromosomes showing protein-coding gene density, DOM–REC SNP density, QTL peaks in the doubled haploid (DH) populations AC (red) and HB (blue), graphical genotypes of eight DH lines per population, and 17 classical trait loci (black, known gene; gray, gene unknown; brown, gene present only in DOM).

**Table 1.** Summary of DOM and REC assemblies and gene annotations.

|  | DOM | REC |
|---|---|---|
| HiFi data (Gb; depth) | 185; 44× | 206; 49× |
| Assembly size (Gb) | 4.25 | 4.22 |
| Pseudomolecules chr1H–7H (Gb) | 4.22 | 4.19 |
| Contigs in chr1H–7H | 573 | 574 |
| Contig N50 (Mb) | 12.9 | 12.7 |
| Unanchored sequences (n; Mb) | 272; 32.5 | 283; 31.9 |
| Complete BUSCOs (%) | 98.1<br>(S 94.8, D 3.4) | 98.2<br>(S 94.7, D 3.5) |
| Fragmented / missing BUSCOs (%) | 0.8 / 1.1 | 0.7 / 1.1 |
| Transposable elements (%) | 84.46 | 84.45 |
| Iso-Seq transcripts aligned (%) | 98.3 of 732,012 | 98.7 of 756,351 |
| High-confidence (HC) genes | 52,067 | 55,169 |
| Protein-coding HC genes | 29,542 | 29,557 |
| Low-confidence genes | 82,204 | 73,698 |

BUSCO and contig N50 values are calculated across all sequences; S, single copy; D, duplicated. For comparison, the barley MorexV3 had 98.0% complete (S 94.5%, D 3.6%), 0.9% fragmented and 1.0% missing BUSCOs; with the same repeat annotation, transposable elements occupied 84.6% of MorexV3.

Of the 732,012 and 756,351 Iso-Seq transcripts, 98.3% and 98.7% aligned to their own assembly, and 82% of all transcripts had a spliced alignment. The annotation yielded 52,067 and 55,169 HC and 82,204 and 73,698 low-confidence (LC) gene models in DOM and REC (Supplemental Table S2). The two parents had almost the same number of protein-coding HC genes (29,542 and 29,557). Most other HC models (19,994 and 23,117) were TE-like: their proteins resembled reverse transcriptases, integrases, or transposases, and only 4% had transcript support compared with 70% of protein-coding genes. The remaining 2,531 and 2,495 HC models were plastid-related (Supplemental Table S2). The 1,819 genes present in only one parent were identified from HC models. Protein-coding HC genes were densest toward the chromosome ends (Fig. 1C). Together, these results establish chromosome-scale assemblies for both parents, with high BUSCO completeness and extensive transcript-supported gene annotation.

### Differences between the parental genomes

The DOM and REC pseudomolecules show chromosome-wide collinearity across all seven chromosomes (Supplemental Fig. S1C). Within this framework, the whole-genome alignment identified 43 inversions of 0.51–16.3 Mb spanning 148 Mb in total (Fig. 1C, Supplemental Table S3). Proximity-ligation contacts were continuous across the breakpoints of the 41 inversions that could be assessed in both parents (Supplemental Fig. S1D). Twenty-six inversions were larger than 1 Mb and nine were 5 Mb or more. They occurred most often on 5H (nine) and 7H (eight).

Comparison of the parental assemblies with MorexV3 revealed which parent differed in gene order (Fig. 1B). For 26 of the 43 inversions, including the two largest inversions between DOM and REC (16.3 Mb on 5H and 16.2 Mb on 6H; 16.8 and 16.2 Mb, respectively, in comparisons with MorexV3) and six of the nine inversions of 5 Mb or more, REC has the MorexV3 order. For 16 inversions, DOM has the MorexV3 order. One inversion at the end of 2H could not be assigned. This assignment was supported by the alignment strand: in the 16 inversions where REC differs from MorexV3, 65–100% of each REC interval aligned to MorexV3 in reverse orientation, compared with only 0–4% in the 26 inversions where DOM differs. The largest inversion relative to MorexV3 is a 26.0 Mb segment of DOM on 7H that includes a 9.5 Mb inversion of REC. In the DOM–REC comparison, this nested arrangement is represented by two inversions of 9.2 and 7.0 Mb on either side of a collinear 10 Mb segment.

The parents differed by 29.5 million SNPs on the DOM pseudomolecules, and these differences followed a clear pattern along the chromosomes (Fig. 1C). Protein-coding genes were concentrated toward the chromosome ends, but DOM–REC SNPs were dense along most of each chromosome. This included the gene-poor regions around the centromeres. The main exceptions were two long blocks with few SNPs on chr1H and chr4H. All nine inversions of 5 Mb or more lay in the pericentromeric low-recombination regions. Among the 17 classical trait loci, *BLP*, *VRN-H2*, and *NUD* carry genes present only in DOM. Thus, despite broad chromosome-wide collinearity, the parents differ along almost the whole length of each chromosome, both in SNPs and in local structure.

### Genetic and physical maps of the DH populations

Of the 1,328 SNPs in the OWB genetic maps, 1,258 were anchored to the DOM pseudomolecules, and physical and genetic marker orders agreed in both populations (Spearman’s ρ = 0.994–1.000 per chromosome; Fig. 2A). The maps spanned 1,252 cM (HB) and 1,293 cM (AC), with a median of 12 crossovers per line; these crossovers were clustered near the chromosome ends. Of the 4.2 Gb between the outermost SNPs, 2.6 Gb (61%) had recombination rates below 0.1 cM/Mb and accounted for only 2.9% (HB) and 4.8% (AC) of the map length. Of the 40 inversions flanked by SNPs (three lay beyond the outermost SNP), 33 recombined at less than 0.1 cM/Mb and 28 at 0 cM/Mb, including all nine inversions of 5 Mb or larger (Fig. 2B, Supplemental Table S3).

**Fig. 2.**
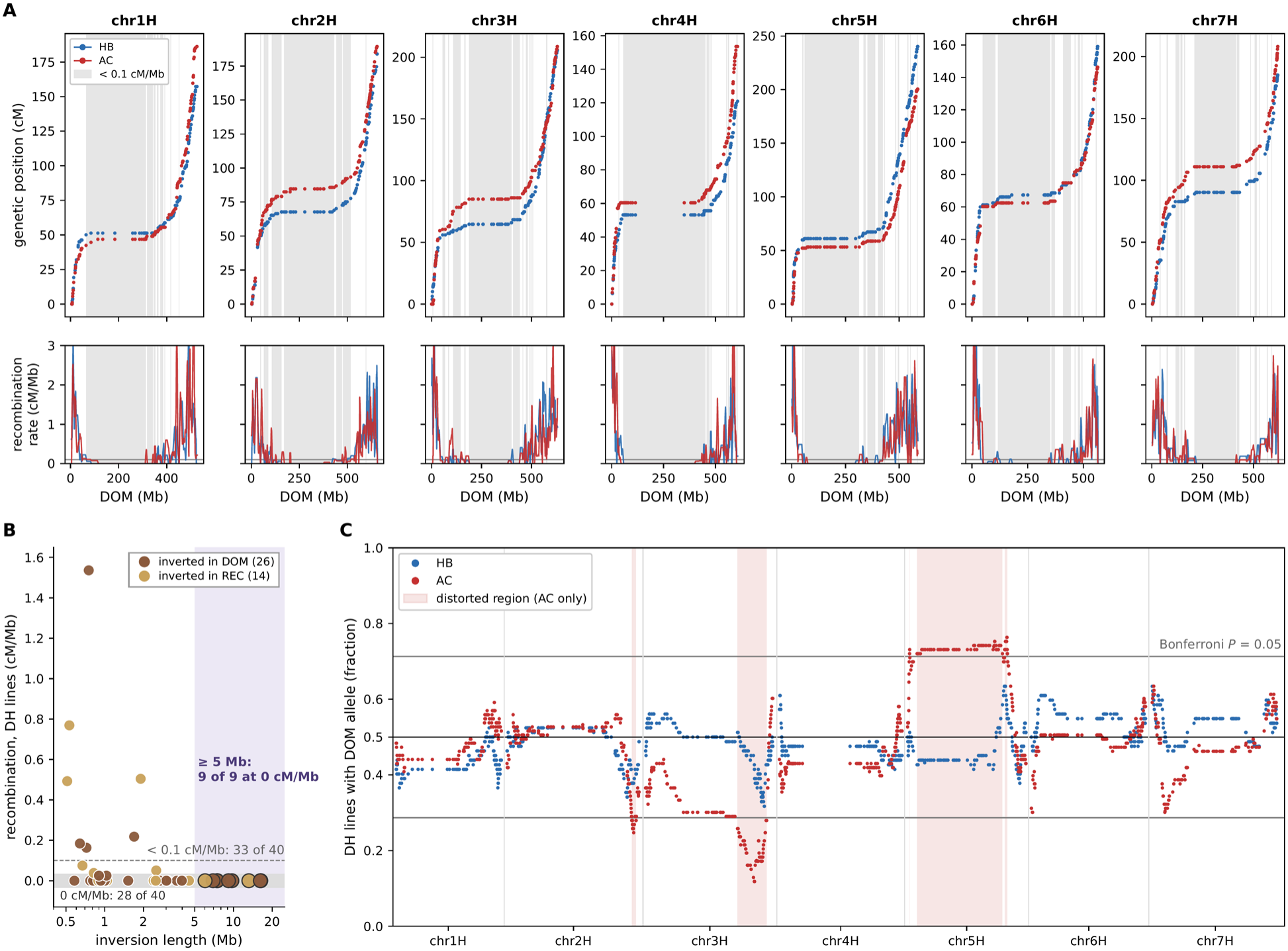
Recombination and segregation in the HB (82 lines) and AC (93 lines) doubled haploid (DH) populations, with SNPs positioned on the DOM assembly. (A) Genetic position (top) and recombination rate (bottom) along DOM chromosomes; gray, regions with recombination below 0.1 cM/Mb. (B) Recombination within DOM–REC inversions against inversion length; colors indicate the parent whose order differs from MorexV3; purple shading, inversions of ≥5 Mb. (C) Fraction of DH lines carrying the DOM allele; each point represents one SNP; black line, 1:1 segregation; upper and lower lines, Bonferroni-corrected thresholds for AC (*P* = 0.05); pink shading, regions of segregation distortion in AC.

Allele frequencies were close to 1:1 in HB, but 216 of the 1,258 SNPs deviated from 1:1 in AC (Fig. 2C). The distorted SNPs clustered in three regions: DOM alleles were in excess on chr5H (12–496 Mb), and REC alleles on chr3H (455–599 Mb) and at the end of chr2H (618–640 Mb). Of the 484-Mb chr5H region, 71% lay in a low-recombination region containing the two largest chr5H inversions, whereas the shorter chr3H and chr2H regions lay mainly in recombining DNA. The chr2H region lies near *ZEO1* (Fig. 1C, 2C), where REC carries the allele for normal plant height, and Cistué et al. (2011) attributed the distortion in this region to allelic differences at *ZEO1* rather than to the DH production procedure itself. The SNPs nearest to the classical loci *VRS1*, *BKN3* (*Kap*), *NUD*, *LKS2*, and *CAD* (*rob*) segregated 1:1 in both populations (χ² test, *P* ≥ 0.12), indicating that the distortion is unlikely to bias the mapping of these loci. Overall, recombination was rare across much of the genome, including most inversions, and apart from *ZEO1*, the distortion in AC did not extend to the classical loci.

### Transposable-element differences between the parents

TEs constitute 84.5% of both parental genomes, with similar compositions dominated by Gypsy (49%), Copia (24%), and CACTA (8%) elements, as in other *Hordeum* genomes (Feng et al. 2026). Despite this similarity, the parents differed in the presence or absence of individual TEs. Of the 128,694 larger indels (50 bp to 100 kb), 98,881 (77%) spanning 383 Mb in total were TE indels (Fig. 3A). Copia accounted for 47% of the TE-indel sequence, twice its genomic proportion, reflecting the large contribution of near-complete Copia elements (Supplemental Fig. S2A). These indels were not associated with significant expression differences in nearby genes (Supplemental Fig. S2B). Along the chromosome arms, the proportion of Gypsy decreased from 54–56% in the centromere-proximal region to 23% at the telomeric ends, whereas CACTA content increased to 13%. Gene density and recombination rate increased toward the telomeres, but SNP and TE-indel densities varied much less (Fig. 3B).

**Fig. 3.**
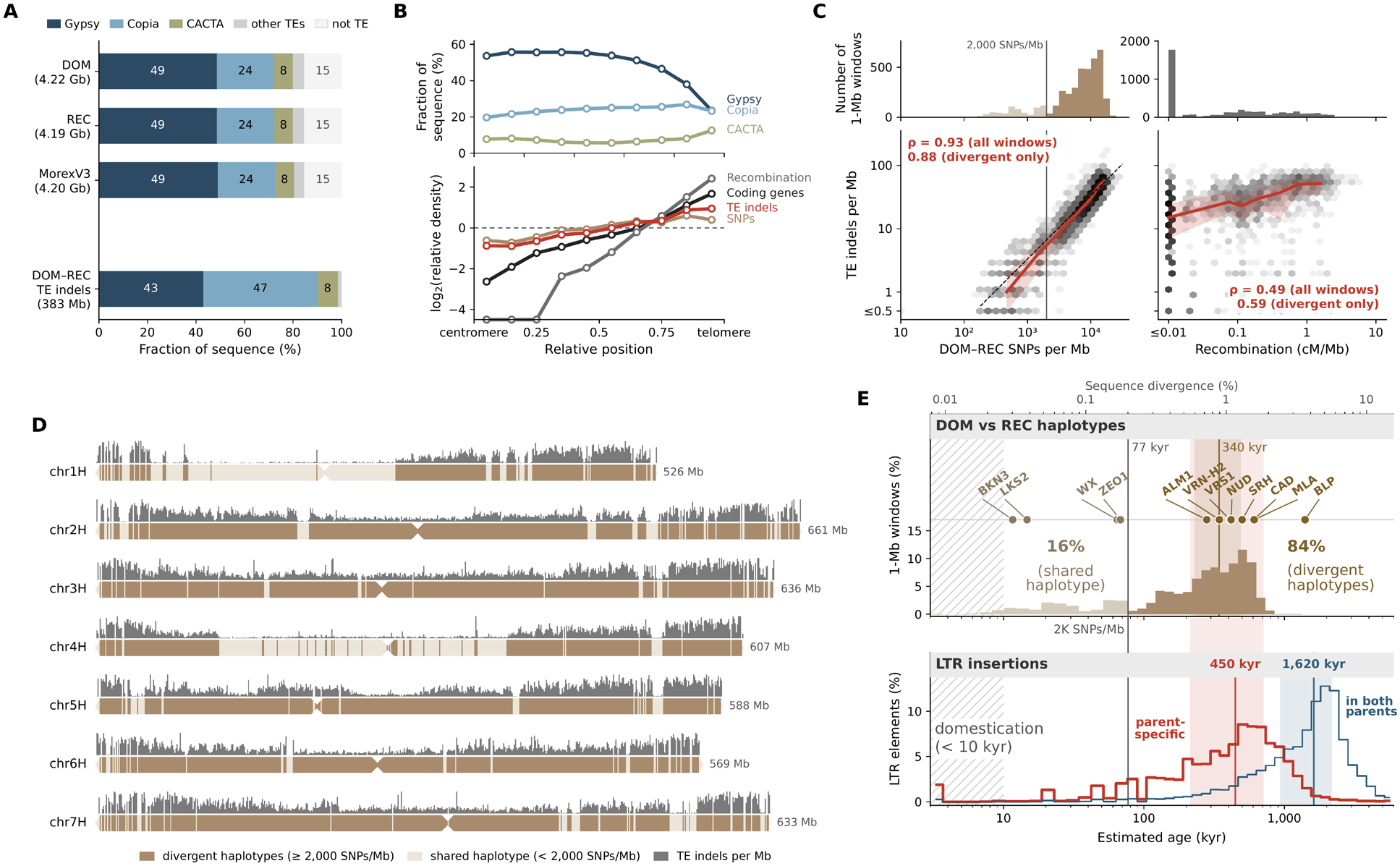
Transposable elements (TEs) and the haplotype mosaic of the OWB parents. (A) TE composition in DOM, REC, and MorexV3 and of DOM–REC TE indels. (B) TE superfamily fractions (top) and feature densities relative to genome-wide values (bottom) along DOM chromosome arms; dashed line, genome-wide value. (C) TE indels against SNPs (left) and recombination (right) in 1-Mb DOM windows. ρ, Spearman’s correlation; vertical line (also in E), threshold between shared and divergent haplotypes. (D) DOM chromosomes classified by haplotype type in 1-Mb windows, with TE indels per Mb above. (E) Estimated time since the DOM and REC sequences last shared an ancestor, in 1-Mb windows and at the 12 classical loci with a known gene (top; ages at *MLA* and *BLP* are approximate because less than 0.5 Mb of their windows aligned), and insertion ages of full-length LTR retrotransposons present in only one parent or in both parents (bottom) on a common age axis.

To examine the relationship between TE-indel distribution and sequence divergence, we classified 1 Mb windows by SNP density. In 16% of the windows, SNP density was below 2,000 per aligned Mb, mostly in long blocks such as chr1H 109–281 Mb and chr4H 116–385 Mb, whereas 36% had more than 10,000 SNPs per aligned Mb (Fig. 3C, 3E). We refer to the low-density regions as shared haplotypes and the remaining regions as divergent haplotypes. The divergent-haplotype windows (84%) contained 98% of the TE indels, and TE-indel density correlated strongly with SNP density (ρ = 0.93 across all windows and 0.88 within divergent-haplotype windows) but less strongly with recombination rate (ρ = 0.49 across all windows and 0.59 within divergent-haplotype windows). After accounting for SNP density, TE-indel density was only weakly correlated with recombination rate (partial ρ = 0.30 across all windows). The shared-haplotype windows formed long blocks with almost no TE indels. Thus, TE differences between the parents follow haplotype divergence more closely than recombination, and the two genomes form a mosaic of shared and divergent haplotypes (Fig. 3D).

The threshold of 2,000 SNPs per Mb corresponds to an estimated time of approximately 77 thousand years (kyr), predating domestication (Zohary et al. 2012). The estimated insertion ages of parent-specific long terminal repeat (LTR) elements overlapped substantially with the times when the sequences in divergent haplotypes last shared an ancestor (Fig. 3E). The median ratio of the divergence between the two LTRs of an element to the local DOM–REC sequence divergence was 0.80 for parent-specific elements and 4.4 for elements present in both parents (Supplemental Fig. S3); these ratios do not depend on the assumed substitution rate. Only 2.0% of parent-specific LTR elements had estimated insertion ages below 10 kyr. Parent-specific elements remained much younger than elements present in both parents whether they were classed as insertions in one parent or deletions in the other by comparison with MorexV3. Thus, most TE differences between the parents are nearly as old as the haplotypes that carry them and predate domestication.

### Parental variants at the classical trait loci

Of the 17 classical trait loci listed for the OWB populations (Krause et al. 2025), *VRN-H1* is identical in both parents and does not segregate; it was listed because of its historical role in the epistasis with *VRN-H2* (Szűcs et al. 2007). Of the remaining, 12 traits could be assigned to a causal gene (Fig. 4A); four (*Cer-yy*, *wst*, *Pub1*, and *HSH*) are known only as mapped intervals. Among them, one parent carries a variant that fits the trait difference, REC at eight and DOM at four, including *Zeo1.b* reported in DOM (Houston et al. 2013), and the published sequence of the *waxy* allele of Mochimugi D matches REC over 4.8 kb (Domon et al. 2002). The DOM MLA protein is identical to MLA6 (Halterman et al. 2001), whereas the REC MLA protein matches no published resistance allele (closest, MLA16-1, 91% identity).

**Fig. 4.**
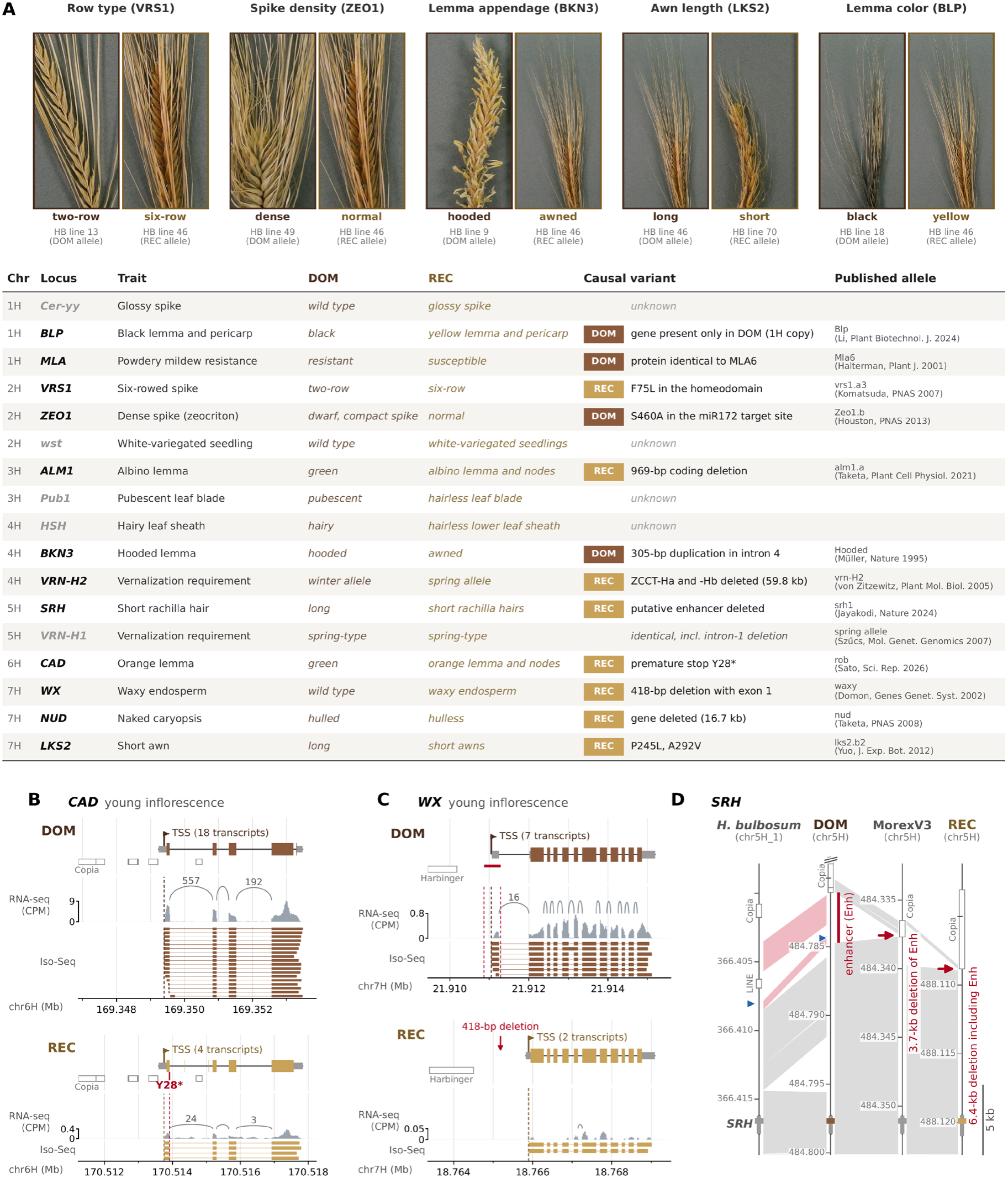
Variants of the OWB parents at 17 classical trait loci. (A) Top, representative spikes of HB doubled haploid lines differing at the named locus (photographs: barleyworld.org, Oregon State University Barley Project). Bottom, parental phenotypes, causal variants, and published alleles. (B, C) Gene models of *CAD* (B) and *WX* (C) in DOM (top) and REC (bottom), with RNA-seq coverage and Iso-Seq transcripts from young inflorescences. Red, REC premature stop codon (B) and exon-1 deletion (C). (D) Structural variation upstream of *SRH*, containing a putative enhancer; blue triangles, enhancer motif CATCGGATCCTT.

Our assemblies and transcripts confirmed several of these variants and their effects directly. All REC Iso-Seq transcripts of *CAD* carried a premature stop codon in place of tyrosine 28 (Y28*), and *CAD* expression was lower in REC in all four tissues (Fig. 4B). The REC transcripts of *WX* lacked the non-coding first exon and were scarce in all sampled tissues, although the developing endosperm, where *WX* acts, was not sampled (Fig. 4C). The REC transcripts of *ALM1* contained only three exons, consistent with the genomic deletion of the other three. At *SRH*, DOM and both *H. bulbosum* haplotypes carry the putative enhancer, whereas REC and MorexV3 lack it through deletions with different boundaries (Fig. 4D), suggesting independent losses in REC and MorexV3.

None of the variants at *VRS1*, *LKS2*, *CAD*, *ALM1*, *WX*, *BKN3*, *ZEO1*, *NUD*, and *VRN-H2* involved a TE; TEs lay only at the ends of the structural changes at *VRN-H2* and *SRH*, where the REC deletion starts inside a Copia retrotransposon (Fig. 4D, S4, S5). Four of the 12 variants lie in shared-haplotype windows and eight in divergent-haplotype windows (Fig. 3E). Within 50 kb of the gene, SNP density remained below 2,000 per Mb at *ZEO1*, *BKN3*, and *LKS2* but reached 4,343 at *WX*, which had no SNP within the gene. Thus, at all 12 segregating classical loci with a known gene, the causal variant could be assigned to one parent, and most of these variants were structural variants rather than TE insertions.

### Prioritizing candidate genes with LEAD

Most mapped intervals contain many genes. Genes present in only one parent offered direct candidates in a few of them. Of the 1,819 HC genes present at syntenic positions in only one parent (1,016 in DOM and 803 in REC; Supplemental Table S4), several lay within mapped intervals. These included the *NUD* and *VRN-H2* genes deleted in REC (Supplemental Fig. S4, S5) and a *CER4* homolog absent from REC in the uncloned *Cer-yy* interval. Among the 95 expressed coding genes in this interval, only ten had a frameshift or premature stop codon or lacked a syntenic copy in REC (Supplemental Table S5). As only a few intervals contained readily identifiable candidate genes, we developed the LEAD (LOD, Evidence, and Ancestral/Derived) model to improve the prioritization of candidate genes beyond LOD alone (Fig. 5A).

**Fig. 5.**
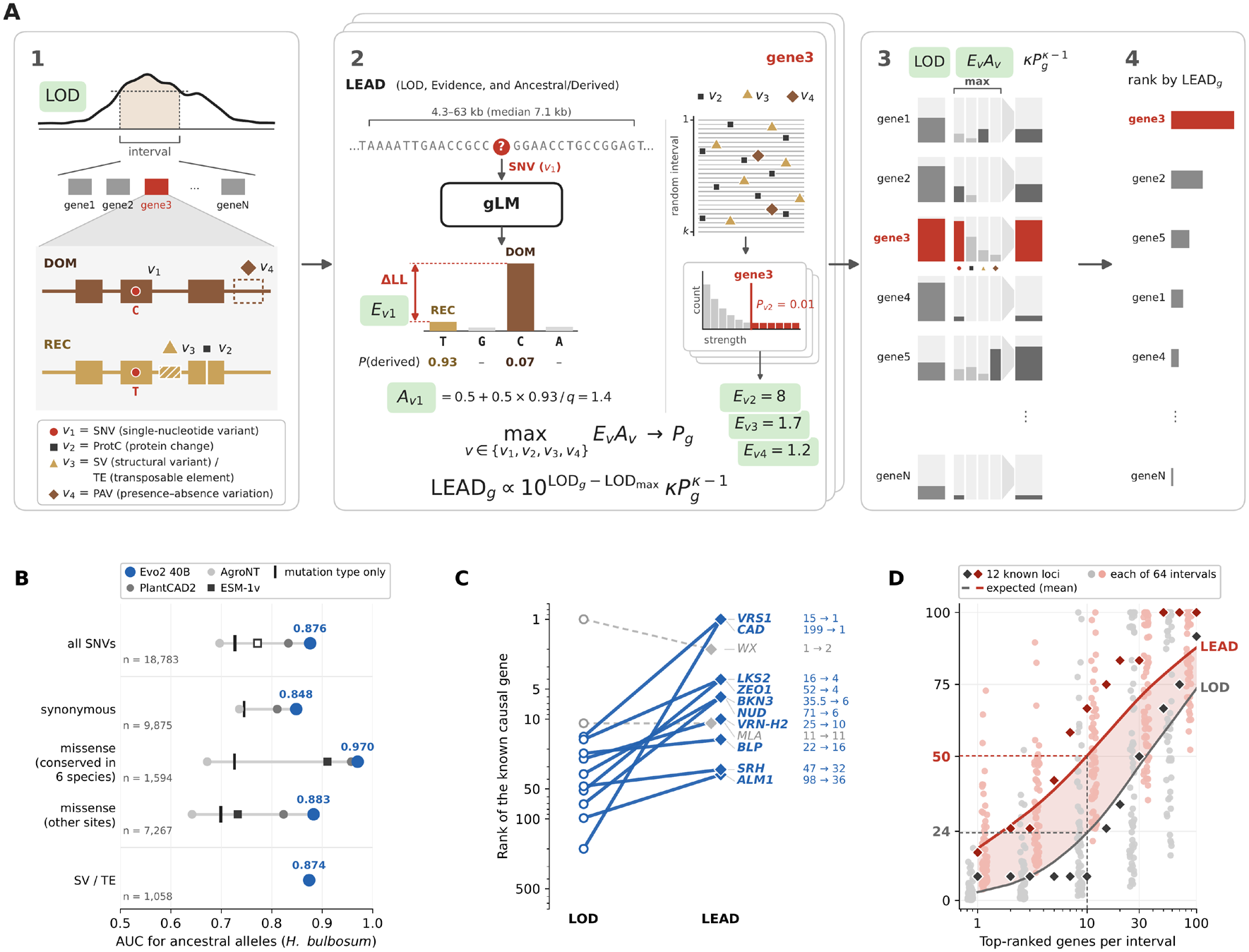
Ranking candidate genes with the LEAD (LOD, Evidence, and Ancestral/Derived) model. (A) Scheme. 1, LOD profile and parental sequence differences in a trait interval. 2, Evo2 score ΔLL, a log-likelihood ratio of the REC to the DOM base, and each kind of difference give the effect weight *E_v_* of each difference; how much more often than expected it arose in the derived parent gives *A_v_*. 3, for each gene, the LOD and *P_g_*, the share of genes in random intervals with an equally strong or stronger difference, set the gene weight. 4, gene ranking by LEAD score. (B) Area under the receiver operating characteristic curve (AUC) for ancestral alleles inferred from *Hordeum bulbosum*, for three genome language models, the protein language model ESM-1v (missense only; open square), and mutation type alone. (C) Ranks of known causal genes at 12 classical loci by LOD alone and LEAD. (D) Percentage of causal genes recovered by testing top-ranked genes in each interval; dashed lines, top 10 genes. gLM, genome language model.

To predict the derived allele, we scored 48,281 coding single-nucleotide differences across 7,061 genes with the genome language model Evo2 40B (Brixi et al. 2026), which evaluates nucleotide substitutions based on their broader sequence context. Among the 39% of coding single-nucleotide differences resolved with *H. bulbosum*, Evo2 distinguished ancestral from derived alleles with an area under the receiver operating characteristic curve (AUC) of 0.876. It outperformed PlantCAD2 (Zhai et al. 2026) and AgroNT (Mendoza-Revilla et al. 2024) at single-nucleotide differences and ESM-1v (Meier et al. 2021) at missense sites (Fig. 5B). For 1,058 indels of 50 bp or more in the same genes, including TE indels, whose ancestral state was resolved with *H. bulbosum*, Evo2 achieved an AUC of 0.874. However, Evo2 did not single out causal genes: when the maximum Evo2 score of each of the 4,046 genes in the trait intervals was compared with those in random intervals, none reached a false discovery rate below 0.2 (Supplemental Fig. S6).

We tested LEAD at the 12 classical loci with a known gene. It raised the median rank of the causal gene from 30 with LOD alone to 6 and placed eight causal genes, instead of one, among the ten highest-ranked genes of their intervals (Fig. 5C). Eleven of the 12 causal genes, compared with seven with LOD alone, were among the candidates holding 90% of the LEAD score. Across all 64 trait intervals, which comprised classical loci, QTLs for both DH populations, and qualitative traits scored in a field trial of the HB population, the expected proportion of causal genes among the ten highest-ranked candidates increased from 24% with LOD alone to 50% with LEAD (Fig. 5D, Table 2).

**Table 2.** Performance of LEAD in OWB and in two other barley crosses.

| Cross | Locus<br>(trait) | Lines | Peak LOD | High-confidence genes in interval | Rank |  | AUC<br>(Evo2) |
|  |  |  |  |  | LOD | LEAD |  |
|---|---|---|---|---|---|---|---|
| OWB<br>(DOM × REC) | 12 loci | 175 | 23.5 (2.2–24.7) | 129 (48–323) | 30 | 6 | 0.876 |
|  | 12 loci,<br>leave-one-out | 175 | 23.5 (2.2–24.7) | 129 (48–323) | 30 | 11 | – |
| Haruna Nijo × OUH602 | *BTR1*<br>(brittle rachis) | 93 | 28 | 33 | 4 | 1 | 0.887 |
|  | *QSD1*<br>(seed dormancy) | 93 | 24.6 | 71 | 5 | 8 | 0.887 |
| HEB-25 F17<br>(Barke × HID249) | *Ppd-H1*<br>(heading date) | 53 | 15.6 | 209 | 49 | 1 | 0.893 |
| HEB-25 F03<br>(Barke × HID055) | *Ppd-H1*<br>(heading date) | 75 | 9.2 | 227 | 37.5 | 1 | 0.886 |
| HEB-25 F21<br>(Barke × HID357) | *Ppd-H1*<br>(heading date) | 50 | 7.08 | 355 | 105 | 6 | 0.887 |

For OWB, the median over the 12 classical loci with a known gene. AUC, derived versus ancestral alleles of coding single-nucleotide differences, judged against *H. bulbosum*. Peak LOD is the highest LOD among the genes of the interval. Ranks are averaged over tied genes. In F21, one gene of the interval had no Evo2 score and 355 of its 356 genes were ranked.

In leave-one-locus-out tests, in which the model was selected using the other 11 loci, the held-out causal genes had a median rank of 11 (Supplemental Fig. S7A). *ZEO1* was the only locus whose rank improved when the loss of a miRNA target site was counted as an evidence term in LEAD. When *ZEO1* was left out, the evidence term for the miRNA loss was therefore not selected, and its rank fell from 4 to 41. Without the effect weights, the expected proportion of causal genes among the top ten candidates fell to 30% and the median rank to 29. Without the A/D term or the Evo2 scores, the median rank worsened to 10.5 and 13, respectively. Without the LOD term, the median number of candidate genes increased from 80 to 147, indicating a reduced ability to narrow down candidates (Supplemental Fig. S7B, Supplemental Table S6). Finally, we applied LEAD to the four classical loci with unknown causal genes and narrowed the candidate lists to 22–81 genes (Supplemental Fig. S7C).

### Performance of LEAD in other crosses

We applied LEAD to two crosses of cultivated with wild barley: Haruna Nijo × OUH602 (Sato et al. 2021; Sakkour et al. 2022) and three families of the nested association mapping population Barke × wild barley HEB-25 (Maurer et al. 2015) whose parents have public assemblies. Judged against *H. bulbosum*, Evo2 distinguished derived from ancestral alleles as well as in OWB (AUC 0.887 and 0.886–0.893). In Haruna Nijo × OUH602, the causal genes *BTR1* and *QSD1* ranked 1 and 8 among 33 and 71 genes, compared with 4 and 5 with LOD alone (Table 2).

In HEB-25 family F17, *Ppd-H1* ranked first among 209 genes in the heading-date interval, compared with rank 49 with LOD alone; in families F03 and F21 it ranked first among 227 genes and sixth among 355 genes, compared with ranks 37.5 and 105 with LOD alone. At the causal glycine-to-tryptophan change in the CCT domain of *Ppd-H1*, which *H. bulbosum* did not resolve, Evo2 predicted the Barke allele as derived as expected for the late-flowering *ppd-H1* allele (Turner et al. 2005); treating Barke as the derived parent doubled the LEAD score of *Ppd-H1* in F17, from 9.0% to 18.4%. LEAD therefore ranked *Ppd-H1* first in two of the three families, which share the same Barke allele and so test a single locus.

### OWB genome portal and use in teaching

To facilitate the use of these data in both research and education, we developed the Kazusa OWB genome portal (https://fgi.kazusa.or.jp/database/OWB/). Its genome browser displays the parental assemblies side by side and links each gene model to functional annotations and predicted protein structures. The portal also integrates the genotypes, genetic maps, and phenotypes of the DH populations, enabling users to map traits, prioritize candidate genes within mapped intervals using LEAD scores, and simulate DH lines via genomic best linear unbiased prediction (GBLUP).

By uniting these data and analytical tools in a single platform, the portal allows users to trace a trait from phenotype to candidate gene without installing software. The 64 traits, including those associated with classical loci, provide a versatile platform for teaching, from illustrating Mendelian inheritance to hands-on QTL mapping. Students can even score phenotypes in class, upload their measurements, and map the underlying loci themselves, directly connecting genetic concepts with practical genomic analysis.

## Discussion

Pangenomes and genus-wide assemblies catalog diversity across *Hordeum* (Jayakodi et al. 2024; Feng et al. 2026), but linking this diversity to traits requires segregating populations. Parental assemblies are also available for Haruna Nijo × OUH602 (Sato et al. 2021; Sakkour et al. 2022), a cultivar × wild barley cross that mainly separates wild and domesticated traits. In contrast, OWB crosses two mutant-derived stocks, and 16 classical morphological traits segregate among its 175 DH lines (Krause et al. 2025). Here, we assembled both OWB parental genomes at chromosome scale for the first time and integrated them with anchored genetic maps, 64 mapped traits, and candidate-gene prioritization. Our assemblies revealed an unexpected mosaic structure in DOM and REC, which were derived from multiple mutant stocks (Wolfe and Franckowiak 1991). Their genomes comprise both deeply divergent and closely related shared haplotypes.

This mosaic structure also revealed a clear association between haplotype divergence and TE variation. Divergent haplotypes contained 98% of the TE indels. In these regions, the DOM and REC sequences last shared an ancestor more than 77 kyr ago, before barley domestication (Zohary et al. 2012). Nearly all parent-specific TEs were also inserted before domestication. In contrast, shared haplotypes, in which the DOM and REC sequences share a more recent ancestor, carried mutations such as *ZEO1*, *BKN3*, and *LKS2*. Thus, most TE differences between the parents reflect the inheritance of old haplotypes rather than recent transposition. These old haplotypes may match the older of two divergence peaks among cultivated barley haplotypes (Guo et al. 2025b). These estimates are approximate because they rest on a rice substitution rate (Ma and Bennetzen 2004) and on only two genomes. Together, these findings show how a single biparental cross can capture both ancient haplotype diversity and recent mutations associated with trait variation.

At the classical trait loci, our analysis identified structural variation, rather than the abundant TE differences between the parents, as the predominant source of the phenotypes. Seven of the 12 variants were structural, predominantly deletions in REC. These structural variants, together with the premature stop codon at *CAD*, suggest that loss of function underlies many recessive alleles in REC. At *SRH*, the putative enhancer retained in DOM and *H. bulbosum* appears to have been lost independently in REC and MorexV3 through deletions with different boundaries. Repeated duplications of the amino acid transporter at *BLP* likewise arose independently in barley (Li et al. 2024). TEs, by contrast, played no part in the variants at nine of the classical genes and appeared only at the edges of the structural changes at *VRN-H2* and *SRH*. A role for TEs in regulatory variation, however, cannot be ruled out.

The assemblies also revealed genomic features that complicate the identification of causal genes at other loci. Crossovers occur mostly in gene-rich distal regions, as in other barley crosses (IBSC 2012), leaving pericentromeric regions and regions within large inversions (**≥**5 Mb) inherited as intact blocks, with trait-associated variants remaining linked to many other differences. Shared haplotypes present a different issue: few parental differences are available as markers, and few candidate differences occur within a defined interval. Low recombination may also increase selection-associated distortion, which in AC extended furthest on chr5H, likely through anther-culture selection (Cistué et al. 2011; Devaux et al. 1995). Despite these limitations, the parental assemblies provide a catalog of sequence differences within mapped intervals. These differences can be tested directly in homozygous DH lines, shifting gene discovery from locating intervals to identifying causal differences.

LEAD combines two complementary signals: recombination indicates where a causal variant lies, and sequence constraint indicates which variant is likely to disrupt function. Sequence constraint, as captured by genome language models, is particularly informative in the OWB cross because many classical alleles are derived loss-of-function changes affecting conserved sequences. LEAD may be less effective for regulatory variants, as suggested by *SRH* and *ZEO1*. It also leaves two kinds of difference aside: changes outside coding sequences and their 50-kb flanks, which are not scored, and changes in low-confidence gene models, which enter the calculation but are not ranked. Noncoding sequence models and pan-transcriptome expression data (Guo et al. 2025a) may extend it to such variation.

In two crosses between cultivated and wild barley, Evo2 predicted derived alleles as accurately as in OWB. Applied without parameter modification, LEAD prioritized the known gene, ranking it first at two of three loci. At *Ppd-H1*, where the outgroup left the causal change unresolved, the derived-parent call rested on Evo2 alone, indicating that Evo2 can supply this signal without an outgroup. More loci and crops without a close relative for resolving ancestral alleles are needed to establish how broadly this approach can be applied.

Chromosome-scale assemblies of both OWB parents, together with anchored genetic maps and LEAD, provide a framework for connecting classical traits and QTLs to parental sequence differences, including causal alleles at cloned loci and candidate variants at uncloned loci. Released through the Kazusa OWB genome portal, these resources support both gene discovery in barley and hands-on teaching of genetics.

## Methods

### Sequencing, assembly and annotation

DOM and REC were sequenced with PacBio Revio HiFi reads and AssemblyLink proximity-ligation reads. RNA from seedling roots, etiolated seedling shoots, young inflorescences, and flag leaves was sequenced by RNA-seq and Iso-Seq. HiFi reads were assembled with hifiasm v.0.19.4 (Cheng et al. 2021). Contigs were ordered and oriented into chr1H–7H with the proximity-ligation reads in TRITEX (Monat et al. 2019), guided by MorexV3. Completeness of DOM, REC, and MorexV3 was assessed with BUSCO v.6.1.0 and embryophyta_odb12 (Tegenfeldt et al. 2025).

RNA-seq reads were aligned with HISAT2 v.2.2.3 (Kim et al. 2019) and quantified as transcripts per million (TPM) with StringTie v.3.0.3 (Pertea et al. 2015). Iso-Seq transcripts were aligned with minimap2 v.2.31 (Li 2018). Gene models were predicted from these transcripts, Triticeae TrEMBL proteins (White et al. 2025), and Helixer v.0.3.6 (Holst et al. 2026), and the models were combined and the highest-scoring transcript at each locus was selected with Mikado v.2.3.2 (Venturini et al. 2018). Models were classed as high (HC) or low confidence by BLASTP similarity to TREP and to reference proteins of flowering plants and Poaceae (Mascher et al. 2017), and separately as protein-coding, TE-like, or plastid-related. Transcript support required TPM ≥ 1 in one tissue or an overlapping Iso-Seq transcript (Supplemental Table S2). Repeats were soft-masked with RepeatMasker v.4.2.2 (Tarailo-Graovac and Chen 2009) and TREP release 19 (Wicker et al. 2002).

### Comparison of the parental genomes

REC was aligned to DOM, and each parent to MorexV3, with minimap2. SNPs and indels of 50 bp to 100 kb were called from the primary alignments. An indel was counted as a TE indel when at least 80% of its sequence was masked as TE in the parent carrying it. Inversions were chains of opposite-strand alignments spanning at least 0.5 Mb, with opposite-strand blocks covering at least half of the span, with continuous proximity-ligation contacts across both breakpoints in both parents where read coverage allowed (Supplemental Table S3). Windows of 1 Mb on DOM with fewer than 2,000 SNPs per aligned Mb were classed as shared-haplotype and the others as divergent-haplotype windows. Insertion ages of LTR retrotransposons (Fig. 3E, S3) were estimated from the divergence *K* between their two LTRs (SanMiguel et al. 1998) as *T* = *K*/2*μ*, where *μ* = 1.3 × 10⁻⁸ substitutions per site per year (Ma and Bennetzen 2004). The time to the most recent common ancestor of the DOM and REC sequences in each window was estimated as *t* = *D*/2*μ*, where *D* is the number of SNPs per aligned base; the threshold of 2,000 SNPs per Mb thus corresponds to approximately 77 kyr. This estimate gives the age of the haplotypes in each window, not the time of a single split between the DOM and REC lines.

An HC gene was present in only one parent when its longest protein, aligned to the other genome with miniprot v.0.18 (Li 2023), had no match (≥ 30% coverage, ≥ 70% identity) within 15 Mb of its syntenic position and the matching region had no assembly gap; TE-like models were excluded (Supplemental Table S4). In the trait intervals, large-effect differences (Supplemental Methods) and absences in REC were confirmed in the same way (Supplemental Table S5).

### Linkage and trait mapping

We used the genotypes and genetic maps of the HB (82 lines) and AC (93 lines) DH populations (Cistué et al. 2011). Their SNPs (Close et al. 2009) were placed on DOM by aligning the unigene sequences that carry them with minimap2, and SNPs with a unique alignment on the chromosome of the genetic map were kept. Qualitative traits were scored in HB at Kurashiki, Japan, in 1997 (Supplemental Table S7), whereas those in AC were recorded as present or absent. Recombination rates were calculated as cM/Mb between adjacent SNPs, and low-recombination regions were 1-Mb windows below 0.1 cM/Mb.

QTLs were mapped in each population by Haley–Knott regression (Haley and Knott 1992), with further QTLs added as covariates by forward selection, 5% genome-wide thresholds from 1,000 permutations, and 1.5-LOD support intervals. Both populations were also mapped together, with population as a covariate. Classical traits were mapped as single loci: at each SNP, the lines whose trait score and genotype disagreed were counted as recombinants, under the phase giving the smaller count, and the LOD of linkage for a binary trait was computed from that count. Segregation at each SNP was tested by χ² with a Bonferroni correction over all anchored SNPs.

### Variant scoring with language models

Single-nucleotide differences in the coding sequences of genes in the trait intervals, and of 98 random intervals of 50 consecutive transcript-supported HC genes, were scored with Evo2 40B (Brixi et al. 2026) without fine-tuning, in genomic windows spanning each gene and its flanking sequence (the longer of the two parental windows; 4.3–63 kb, median 7.1 kb). In parental haplotype *b* (DOM or REC), *s_b_* is the natural-log ratio of the probability of the REC base to that of the DOM base at the site, both evaluated in the window of that haplotype and averaged over the two strands; on each strand only the bases preceding the site condition the prediction, so the two strands together use the sequence on both sides, and the score of a difference is

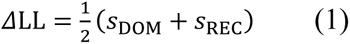

Indels of 50 bp or more were scored at their junctions: the 500 bp shared by both parents on each side of the junction were read after 3 kb of preceding sequence, with and without the insertion, and the two sides were averaged. Missense differences were also scored with ESM-1v (Meier et al. 2021), and single-nucleotide differences with PlantCAD2 (Zhai et al. 2026) and AgroNT (Mendoza-Revilla et al. 2024). The ancestral allele was the parental allele shared by both haplotypes of the haplotype-resolved *H. bulbosum* assembly (GenBank accession GCA_963514045.1; Feng et al. 2025). *H. bulbosum* was used because it separated from barley long before the DOM and REC sequences last shared an ancestor; closer references were less accurate (Supplemental Methods). Each score was compared with these calls by the AUC for the derived allele.

### LEAD framework

Ranks were assigned to DOM HC genes, because the trait intervals were defined on DOM; genes present only in REC within the intervals are listed in Supplemental Table S4. Low-confidence models of an interval entered the calculation but were not ranked. Genes of each trait interval were ranked by LEAD score as follows:

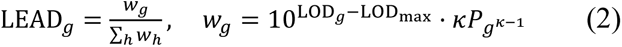

where LOD*_g_* is the LOD at the midpoint of gene *g*, LOD_max_ the peak LOD, the sum runs over the genes ℎ of the interval and *κ* = 0.291, estimated on the 12 classical traits with a known gene (Supplemental Methods). Each difference *v* of a gene was scored: coding single-nucleotide differences by Evo2, loss of protein sequence, indels of 50 bp or more including TEs by their position in or near the gene, absence from REC or non-coding segments present in only one parent near the gene, and lost microRNA target sites. Its effect weight is the upper bound on the Bayes factor against the null (Sellke et al. 2001) corresponding to *P_v_*, the share of random-interval genes (for single-nucleotide differences, of random-interval differences) with a difference at least as extreme,

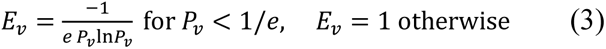

and it is multiplied by a derived factor and maximized over the differences of the gene,

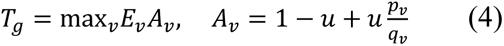

with *u* = 0.5, where *p_v_* is the probability that *v* arose in the parent whose phenotype differs from that of wild barley (the derived phenotype), taken from *H. bulbosum* where it resolved the ancestral state and otherwise from Evo2, and *q_v_* the share of differences of that type arising in that parent; *A_v_* = 1 where no derived parent was set. *P_g_* is the share of random-interval genes with the same number of differences and a *T* at least *T_g_*, multiplied by the share of random-interval genes with any difference; *P_g_* = 1 for a gene without a difference.

Candidate genes were those holding 90% of the LEAD score of an interval. The expected recovery among the top *n* genes was their summed LEAD score averaged over the 64 trait intervals, and the observed recovery the share of the 12 known causal genes ranked within the top *n*. Each known locus was also left out in turn, with the model chosen on the other 11 (Supplemental Fig. S7A), and each part of the model was removed in turn (Supplemental Fig. S7B, Supplemental Table S6). The fixed model was applied once to *Ppd-H1* in HEB-25 families F17, F03 and F21 (Maurer et al. 2015, 2017). *BTR1* and *QSD1* in Haruna Nijo × OUH602 were used in its development. Further details of the methods are given in the Supplemental Methods.

### Kazusa OWB genome portal

The three assemblies, gene models, expression tracks, and parental-difference tracks were loaded into JBrowse 2 v4.3.0 (Diesh et al. 2023), with syntenic DOM–REC gene pairs connected. Each gene was linked to its DOM–REC differences and to its best BLASTP hit in UniProtKB/Swiss-Prot (Viridiplantae; E ≤ 10⁻⁵), and through that hit to its predicted structure in the AlphaFold Protein Structure Database (Jumper et al. 2021). For any recorded or user-supplied trait, the portal scans the genome with single-marker tests (linear regression for quantitative traits and χ² tests for qualitative traits) and lists the genes in the support or co-segregating interval with their LEAD scores. Trait values are predicted from SNP genotypes by GBLUP (VanRaden 2008), with accuracy reported as the correlation between observed and predicted values in cross-validation. For any two selected lines, the portal simulates DH progeny by random recombination along the genetic map and predicts their trait values with the same model.

### Software availability

The LEAD model is implemented in the Python package leadqtl (v1.0.2), which is freely available for academic and nonprofit use under the MIT license at Zenodo (https://doi.org/10.5281/zenodo.25031074). The package holds the model, the example data of the 64 OWB trait intervals, and tests that reproduce the ranks reported here.

### Data access

The PacBio HiFi, proximity-ligation, RNA-seq and Iso-Seq data generated in this study have been submitted to the NCBI BioProject database (https://www.ncbi.nlm.nih.gov/bioproject/) under accession number PRJNA1576466. The genome assemblies have been submitted to GenBank under the same BioProject, and their accession numbers will be made publicly available before acceptance. The assemblies, gene models, expression tracks and parental-difference tracks are available from the Kazusa OWB genome portal (https://fgi.kazusa.or.jp/database/OWB/); the gene models are also archived at Zenodo (https://doi.org/10.5281/zenodo.25071681).

## Acknowledgements

The authors thank the National Bioresource Project, Japan, for providing seed samples of the OWBs. We thank Y. Kishida, C. Minami, K. Ozawa, H. Tsuruoka, and A. Watanabe (Kazusa DNA Research Institute) for their technical assistance. Computational analyses in this study were performed using the KazusaN high-throughput computing system at the Kazusa DNA Research Institute. This work was supported by JSPS KAKENHI grant numbers 23H00333 (to K. Sato), 22H05172 and 22H05181 (to K. Shirasawa), and by the Kazusa DNA Research Institute Foundation (to K. Sato, K. Shirasawa, and SJ. Park).

## Author contributions

KSa and PMH conceived and designed the study. RIW developed the parental stocks DOM and REC. MK, MB, and PMH provided and analyzed the OWB populations, genetic maps, and phenotypic data. TU prepared the RNA samples. KSh performed DNA and RNA sequencing. MM and MPM performed the chromosome-scale scaffolding with TRITEX. TL and MS performed gene annotation. SJP performed the comparative genomic analyses and built the genome portal. KSa, PMH, and SJP wrote the manuscript. All authors read and approved the final manuscript.

